# Microbiome–Metabolome Interactions in Gastric Cancer Progression: Insights from Multi-Omics Analysis

**DOI:** 10.64898/2026.12.03.771105

**Authors:** Jiayang Gong, Qin Wang, Zhe Wang, Yun Shi, Minlan Ren, Tingting Li, Dong Wang, Gang Li, Rui Peng

**Affiliations:** Department of General Surgery, The Affiliated Cancer Hospital of Nanjing Medical University & Jiangsu Cancer Hospital & Jiangsu Institute of Cancer Research, Jiangsu Cancer Center, Nanjing, Jiangsu 210009, China; Department of Oncology, Nanjing Drum Tower Hospital, Affiliated Hospital of Medical School, Nanjing University, Nanjing, China; Medical Center for Digestive Diseases, The Second Affiliated Hospital of Nanjing Medical University, Nanjing, China; Hepatobiliary Center, The First Affiliated Hospital of Nanjing Medical University, Nanjing, China; Key Laboratory of Liver Transplantation, Chinese Academy of Medical Sciences, Nanjing, China; NHC Key laboratory of Hepatobiliary Cancers, Nanjing, China

**Keywords:** gastric cancer, lymphovascular invasion, tissue microbiome, *Enterobacterales*, β-hydroxybutyrate, ketone bodies, metabolomics

## Abstract

The host microbiota is closely associated with the development and progression of various solid tumors, including gastric cancer. This study aimed to investigate whether the gastric microbiota is altered in patients with gastric cancer and whether these alterations are potentially associated with immune dysregulation. We analyzed the microbiota of 33 gastric cancer tissues with lymphovascular invasion and 32 gastric mucosal tissues without lymphovascular invasion using 16S rRNA gene sequencing. We investigated the intratumoral microbiota and metabolic characteristics using 16S rRNA gene sequencing, bioinformatics tools, and untargeted metabolomics. Correlation analysis was used to identify interactions between key microbial taxa and metabolites.

Among 65 paired gastric cancer tissue samples analyzed (33 cases in the lymphovascular invasion-positive V1 group and 32 in the negative V0 group), the first two PCoA axes explained 18.88% and 14.83% of the variation, respectively. LEfSe analysis (LDA score >2) showed different candidate enriched taxa between the groups; taxa on the V1 side included *Enterobacteriaceae, Enterobacter*, and annotations related to *Enterobacter* species. In the targeted metabolomics analysis, 3-hydroxybutyrate (3-HB) was higher in V1 than in V0. In exploratory correlation analyses combining the two groups, GHCA was positively correlated with an *Enterobacterales* taxonomic record (Spearman ρ=0.261, P=0.035, FDR=0.177). In the prognostic analyses, stratification by LVI, pT, and positive lymph node burden was associated with recurrence/progression outcomes. Subsequent network pharmacology and molecular dynamics screening identified the drug molecules OXCT1–D574-0246 and OXCT1–Pimozide. These results indicate a significant association between the microbiota in the gastric cancer tumor microenvironment and depleted β-HB, and suggest that *Enterobacter* may play a role in the development and progression of gastric cancer.

## 1. Introduction

Gastric cancer is the fifth most common cancer worldwide and the second leading cause of cancer-related death globally.[1–5] Even after radical resection, patients differ in their risk of recurrence and metastasis.[6–8] Therefore, identifying pathological features associated with tumor invasion and disease progression, as well as their potential biological context, remains an important direction in gastric cancer research. Lymphovascular invasion (LVI) refers to the entry of tumor cells into lymphatic or blood vessels and is a histological manifestation of the tumor’s capacity for lymphatic or hematogenous dissemination.[9–11] Previous studies have shown that LVI in gastric cancer is associated with lymph node metastasis and poor clinical outcomes, and thus has important implications for risk stratification.[12–18] LVI primarily describes the histological invasive status of a tumor; the changes in tumor cells, stroma, vasculature, and local microenvironment involved in its formation have not been fully elucidated.

The relationship between gastric microbial ecology and the development and progression of gastric cancer has attracted considerable attention.[19–24] The gastric mucosal microbiota may change in the context of chronic inflammation, mucosal injury, and tumor-associated microenvironments; studies have also reported differences in the microbial composition of gastric cancer tissues or mucosa compared with non-tumor states.[25–30] However, the intragastric microbiota is affected by the gastric microenvironment, sampling site, population characteristics, and detection workflow, and the taxa detected are not fully consistent across studies.[31–36] In particular, existing evidence is insufficient to regard specific microbial groups as definitive markers of gastric cancer progression or LVI, especially for low-abundance microbial signals in tumor tissue.[37–40] *Enterobacterales* and its subordinate taxa are therefore candidates worthy of investigation, but whether they have a reproducible association with LVI in gastric cancer and whether this association has functional significance require further study in tissue samples with clearly defined clinical groups.[41, 42]

In addition to the microbiota, tumor metabolic status may also be associated with invasive phenotypes. β-Hydroxybutyrate (β-hydroxybutyrate, β-HB; also called 3-hydroxybutyrate or 3-HB) is one of the major ketone bodies, and its levels may vary with fasting, energy-substrate utilization, and systemic catabolic status.[43–45] β-HB is not merely a readout of energy metabolism; experimental studies suggest that it may also participate in cellular signaling and epigenetic regulation, although its effects on tumor growth or metastasis may differ by tumor type and metabolic context.[46–52] Therefore, when β-HB-related signals are observed in gastric cancer tissue, possible sources such as host nutritional and perioperative status and metabolic utilization by tumor and stromal cells should be considered.[53–56] A single measurement of tissue metabolites may indicate candidate differences, but cannot by itself determine the source of a metabolite, metabolic flux, or the causal direction of its relationship with microbes.[57–64]

16S rRNA gene sequencing can characterize the taxonomic composition of bacterial communities in samples and compare community diversity and candidate taxa across clinical groups.[65–72] Combined with metabolomics and other data, it can further generate hypotheses about associations between microbial composition and host metabolic phenotypes.[73–76] However, amplicon sequencing reflects relative composition; taxonomic resolution is limited by the sequenced region and database annotation, and it cannot directly measure absolute microbial load or metabolic function.[77–80] Gastric cancer tissue may also be a low-microbial-biomass sample; therefore, differential taxa should be interpreted in conjunction with negative controls, contamination control, and independent validation.[81–84] In light of these features, combining 16S rRNA gene sequencing with tissue metabolite detection and comparing groups defined by clinical LVI status may help screen for candidate signals associated with gastric cancer invasion from both microbial and metabolic perspectives, while avoiding overinterpretation of exploratory associations as mechanistic evidence.[85–88]

This study analyzed bacterial community composition and metabolic characteristics in tumor tissues from gastric cancer cases with and without lymphovascular invasion. We focused on *Enterobacterales*-related taxa and candidate metabolic signals such as β-HB. We integrated clinical follow-up data to assess the relationship between candidate features and recurrence or progression, and explored associations between the microbiota and metabolites.

## 2. Materials and Methods

### 2.1. Patient Selection and Specimen Processing

The study was approved by the institutional ethics committee. The principles outlined in the Declaration of Helsinki were followed by the Cancer Hospital of Nanjing Medical University (Approval no. 2020-050). Tissue samples were obtained from 65 surgically resected gastric cancer tumors. Samples were obtained from the biobank of Jiangsu Cancer Hospital (Jiangsu Institute of Cancer Research; research group of the Cancer Hospital of Nanjing Medical University). None of the patients had received neoadjuvant chemotherapy, radiotherapy, or immunotherapy before sampling. Detailed clinical and pathological information for these patients is provided in Table 1 and the Supplementary Materials.

**Table 1.** Clinical and pathological characteristics of the samples.

| Characteristics | Lymphovascular invasion group (V1) (n=32) | No lymphovascular invasion group (V0) (n=33) |
|---|---|---|
| Age, years, median (minimum–maximum) | 68 (36–82) | 63 (29–79) |
| Sex |  |  |
| Male | 21 | 25 |
| Female | 11 | 8 |
| Tumor characteristics |  |  |
| Size, cm, median (minimum–maximum) | 6 (0.2–9) | 5.5 (1.5–9) |
| TNM stage |  |  |
| I | 0 | 5 |
| II | 7 | 10 |
| III | 22 | 14 |
| IV | 3 | 4 |
| Number of examined lymph nodes, median (minimum–maximum) | 25 (11–47) | 23 (11–57) |
| Number of positive lymph nodes, median (minimum–maximum) | 6 (0–30) | 2 (0–33) |
| Distant metastasis | 4 | 4 |

Follow-up data were collected for all patients enrolled in this study. Patients with gastric cancer were examined every six months.

### 2.2. 16S rRNA Gene Sequencing

Total genomic DNA was extracted from gastric cancer tissue samples using the CTAB/SDS method. DNA was diluted to approximately 1 μg/μL with sterile water. DNA quality and concentration were assessed by 1% agarose gel electrophoresis. The V4 hypervariable region of the bacterial 16S rRNA gene was amplified using the barcoded universal primers 515F and 806R. [67] The PCR reaction mixture contained 15 μL of Phusion high-fidelity PCR master mix, 0.2 μM each of forward and reverse primers, and approximately 10 ng of DNA template. The PCR program was as follows: pre-denaturation at 98°C for 1 min; 30 cycles of 98°C for 10 s, 50°C for 30 s, and 72°C for 30 s; followed by a final extension at 72°C for 5 min.

PCR products were analyzed by electrophoresis on 2% agarose gels containing SYBR Green, and products of equal concentration were pooled. The pooled PCR products were purified using a Qiagen gel extraction kit. Sequencing libraries were constructed using the TruSeq DNA PCR-Free Sample Preparation Kit, and sample indexes were added. Library quality was assessed using a Qubit 2.0 fluorometer and an Agilent Bioanalyzer 2100, followed by 250-bp paired-end sequencing on the Illumina NovaSeq platform.

Sequencing data were assigned to individual samples according to unique barcodes. Barcodes and primer sequences were removed. Paired-end reads were merged using FLASH v1.2.7. Filtering was performed according to the quality-control workflow in QIIME v1.9.1. The resulting sequences were compared with the Silva database, and chimeric sequences were identified and removed using the UCHIME algorithm. [65, 67–70]

### 2.3. Liquid Chromatography–Mass Spectrometry Experimental Methods

The metabolomics analysis used a targeted macrometabolomics approach to quantify small-molecule metabolites in human gastric cancer tissue. Samples were thawed on ice, approximately 10 mg of each sample was weighed, and 20 μL of deionized water and 10 zirconia beads were added, followed by homogenization for 3 min. Next, 120 μL of prechilled methanol containing internal standards was added, followed by another 3 min of homogenization and centrifugation at 18,000 × g for 20 min. A 20 μL aliquot of supernatant was transferred to a 96-well plate, and 20 μL of freshly prepared derivatization reagent was added using an Eppendorf epMotion workstation; the reaction was carried out at 30°C for 60 min. Then, 330 μL of 50% methanol diluent, prechilled on ice, was added, followed by centrifugation at 4°C and 4,000 × g for 30 min. A 135 μL aliquot of supernatant was transferred to a new 96-well plate, and 10 μL of internal standard was added before LC-MS analysis.

Chromatographic separation was performed using a Waters ACQUITY UPLC-Xevo TQ-S UPLC-MS/MS system. The columns were an ACQUITY UPLC BEH C18 1.7 μm VanGuard guard column (2.1 × 5 mm) and a BEH C18 analytical column (2.1 × 100 mm). The column temperature was 40°C, and the autosampler temperature was 10°C. Mobile phase A was water containing 0.1% formic acid, and mobile phase B was a mixture of acetonitrile/isopropanol (70:30). The gradient elution program was: 0–1 min, 5% B; 1–5 min, 5%–30% B; 5–9 min, 30%–50% B; 9–11 min, 50%–78% B; 11–13.5 min, 78%–95% B; 13.5–14 min, 95%–100% B; 14–16 min, 100% B; 16–16.1 min, 100%–5% B; and 16.1–18 min, 5% B. The flow rate was 0.40 mL/min, and the injection volume was 5 μL.

Quality control included test mixtures, internal standards, pooled biological quality-control samples, and reagent blanks. Test mixtures were analyzed at the beginning and end of each batch; retention-time shifts were kept within 4 s, and peak signal-intensity differences within 15%. Pooled quality-control samples were prepared alongside study samples and injected once after every 14 samples. Reagent blanks were used to monitor system contamination and column cleaning. Analyses were completed within 48 h after sample extraction and derivatization. Samples were run with pairing within groups and randomization between groups to reduce analytical bias due to run order.[89–92]

### 2.4 Targeted Metabolomics Detection and Quality Control

Small-molecule metabolites in gastric cancer tissue were analyzed by targeted LC–MS/MS. After thawing on ice, approximately 10 mg of each sample was weighed, and 20 μL of deionized water and 10 zirconia beads were added, followed by homogenization for 3 min. After adding 120 μL of prechilled methanol containing internal standards, the sample was homogenized again for 3 min and centrifuged at 18,000 × g for 20 min. A 20 μL aliquot of supernatant was transferred to a 96-well plate, and 20 μL of freshly prepared derivatization reagent was added using an Eppendorf epMotion workstation; the reaction was carried out at 30°C for 60 min. After adding 330 μL of prechilled 50% methanol diluent, the sample was centrifuged at 4°C and 4,000 × g for 30 min. A 135 μL aliquot of supernatant was transferred to a new 96-well plate, and 10 μL of internal standard was added before injection for analysis.

Chromatography was performed using a Waters ACQUITY UPLC–Xevo TQ-S UPLC-MS/MS system equipped with an ACQUITY UPLC BEH C18 VanGuard guard column (1.7 μm, 2.1 × 5 mm) and a BEH C18 analytical column (2.1 × 100 mm). The column temperature was 40°C and the autosampler temperature was 10°C. Mobile phase A was water containing 0.1% formic acid, and mobile phase B was acetonitrile/isopropanol (70:30). The gradient was: 0–1 min, 5% B; 1–5 min, 5%–30% B; 5–9 min, 30%–50% B; 9–11 min, 50%–78% B; 11–13.5 min, 78%–95% B; 13.5–14 min, 95%–100% B; 14–16 min, 100% B; 16–16.1 min, 100%–5% B; and 16.1–18 min, 5% B. The flow rate was 0.40 mL/min, and the injection volume was 5 μL.

Quality control included test mixtures, internal standards, pooled biological quality-control samples, and reagent blanks. Test mixtures were analyzed at the beginning and end of each batch, with retention-time shifts kept within 4 s and peak signal-intensity differences within 15%. Pooled quality-control samples were prepared in parallel with study samples, and one quality-control injection was inserted after every 14 study samples. Reagent blanks were used to monitor system contamination and column cleaning. Analyses were completed within 48 h after sample extraction and derivatization. Samples were injected with pairing within groups and randomization between groups to reduce run-order bias.

### 2.5. Differential Metabolite Screening and Pathway Enrichment

Metabolite signals were compared between the V0 and V1 groups. Differential testing used the two-sided Mann–Whitney U test; effect sizes and fold changes were calculated, and raw P values and Benjamini–Hochberg-adjusted FDRs were reported for multiple metabolite tests. Of 155 metabolites tested for differences in the results, five had P<0.05. OPLS-DA/PLS-DA score plots and permutation tests were used to describe group-discrimination models, and candidate metabolites were displayed using VIP and Z-score plots. Differential metabolites were annotated and enriched against KEGG and SMPDB pathways; pathway topology analysis was performed using MetPA and metabolite set enrichment analysis using MSEA. The number of pathway hits, raw P values, FDRs, and pathway impact values were recorded. Pathway findings were reported as enrichment signals; multiple pathways driven by shared metabolites were not treated as independent validation evidence.[93–97]

3-Hydroxybutyrate (3-HB, also called β-hydroxybutyrate, β-HB) was identified from the corresponding metabolite entry in the targeted assay results. Between-group comparisons used the two-sided Mann–Whitney U test and the rank-biserial correlation effect size; median differences were also assessed by 4,000 bootstrap resamples, with leave-one-out sensitivity analysis.

Associations between microbial abundance and metabolite signals were analyzed in 65 samples with paired 16S and metabolomics data. Spearman rank correlation was used for continuous variables; the overall correspondence between microbial and metabolite distance matrices was assessed using the Mantel test. Correlation coefficients, P values, and FDRs where available were reported.

Candidate metabolite features were selected using random forest, support vector machine recursive feature elimination (SVM-RFE), and the Boruta algorithm, and the overlap among candidates from the methods was compared. Random forest features were ranked by MeanDecreaseGini, SVM-RFE features by recursive elimination rank, and Boruta features were confirmed or rejected by comparing the importance of real features with shadow features.

### 2.7. Clinical Follow-up and Survival Prediction Analyses

The follow-up analysis included 64 cases and 36 recurrence/progression outcome events, including five patients with baseline pM1/stage IV disease. Recurrence/progression-free outcomes were described using the Kaplan–Meier method, and group curves were compared using the log-rank test. A pseudocount equal to half the smallest nonzero value among all 64 cases was added to raw *Enterobacterales* relative abundance before log₂ transformation; values were then Z-standardized using the mean and sample standard deviation across all samples. Kaplan–Meier high- and low-risk groups were subsequently defined using the median of the full-sample linear predictor.[98–100]

A six-factor XGBoost Cox model was built, including *Enterobacterales* abundance, LVI, pT stage, number of positive lymph nodes, maximum tumor diameter, and BMI, with a clinical-factor model as the comparator. pT was one-hot encoded. Model parameters were fixed at max_depth=1, eta=0.03, min_child_weight=5, lambda=5, alpha=0.25, subsample=0.8, and colsample_bytree=0.8, with 250 training rounds. Event-stratified five-fold cross-validation was repeated 10 times, and fold-level out-of-fold C-indices were calculated. TreeSHAP values were calculated from out-of-fold predictions. SHAP values represent each factor’s contribution to the model’s Cox log-risk output, not an absolute recurrence probability.

The fold-level C-index of the model including *Enterobacterales* was compared with that of the clinical-factor comparator under the same splits; the 50 fold scores and paired differences were summarized. Under the existing analysis workflow, abundance transformation, estimation of standardization parameters, and pT one-hot encoding were performed using all 64 cases before cross-validation.

Permutation variable importance from a random survival forest was also used to describe the contribution of variables to model discrimination; univariable and multivariable Cox models were used to assess clinical-factor associations and construct a nomogram. Under the existing Kaplan–Meier analysis workflow, the six-factor penalized Cox model was fitted to all cases, and groups were defined using the median full-sample linear predictor.

### 2.8. Network Pharmacology and Molecular Dynamics Analyses

A candidate protein functional association network was constructed around genes related to ketone-body metabolism. Functional associations were retrieved from the human STRING database, with a combined-score threshold of 0.700. A subnetwork containing 15 genes related to ketone-body metabolism was formed, and node degrees within the subnetwork were counted. D574-0246 and pimozide were included in the candidate drug layer based on previously reported OXCT1 inhibition. STRING functional associations are not equivalent to direct physical interactions; the network results were used to propose candidates for subsequent validation.

Explicit-solvent molecular dynamics pilot simulations were performed for the docked OXCT1–D574-0246 and OXCT1–pimozide complexes, with two independent 5 ns simulations for each ligand. As shown in the figure, OXCT1 chain A Cα RMSD was calculated using the first production-phase frame as the reference; ligand heavy-atom RMSD was calculated after local backbone alignment of the binding pocket and correction for periodic boundary effects. The proportion of initially docked contact residues remaining within 4.5 Å of the ligand was used to represent pocket-contact retention, and the minimum distance between ligand heavy atoms and chain A Glu344 was calculated. Trajectories were sampled every 10 ps; thicker curves show a centered 50 ps moving average.

### 2.9. Statistical Principles

All statistical tests were two-sided. Unless otherwise specified, P<0.05 was used as the statistical threshold. For multiple testing, Benjamini–Hochberg-adjusted FDRs or the corresponding Holm-adjusted results were also reported. All cross-omics correlations, pathway enrichment, feature selection, and prediction-model results were interpreted as exploratory findings.

## 3. Results

### 3.1. Microbiota Differ Between V1 and V0 Gastric Cancer Tissues

The number of species detected differed between gastric cancer tissues with lymphovascular invasion (V1 group) and those without lymphovascular invasion (V0 group) (Figure 1A). Alpha diversity was analyzed using the Shannon and Simpson indices (Figure 1B–D), while beta diversity was analyzed using ANOSIM (Figure 1E) and PCoA based on Bray–Curtis distance (Figure 1 F). The results indicated differences in alpha and beta diversity between cancer tissues with lymphovascular invasion (V1 group) and those without it (V0 group). These findings reveal differences in species richness and community composition between the V1 and V0 cancer tissues, suggesting differences in the intratumoral microbiota between the two tissue groups (Figure 1). LEfSe analysis was used to identify dominant bacterial taxa between the two tissue groups. With an LDA score >2 as the screening criterion, the dominant taxa in gastric cancer intratumoral tissue were primarily *Enterobacteriaceae, Enterobacter*, and *Enterobacter*-related taxa in the V1 group; taxa primarily enriched in the V0 group included Acidovorax, Lactococcus, Escherichia-Shigella, Vibrio, Solobacterium, Malikia, Ochrobactrum, and Cutibacterium (Figure 2A). KEGG and SMPDB database analyses (in silico) highlighted several key metabolic pathways in gastric cancer, including ketone-body synthesis and degradation, butyrate metabolism, and ketone-body metabolism (Figure 2B). Genomic DNA—gel concentration: 1%; voltage: 100 V; electrophoresis time: 40 min; PCR product—gel concentration: 2%; voltage: 80 V; electrophoresis time: 40 min (Supplementary Figure 1).

**Figure 1.**
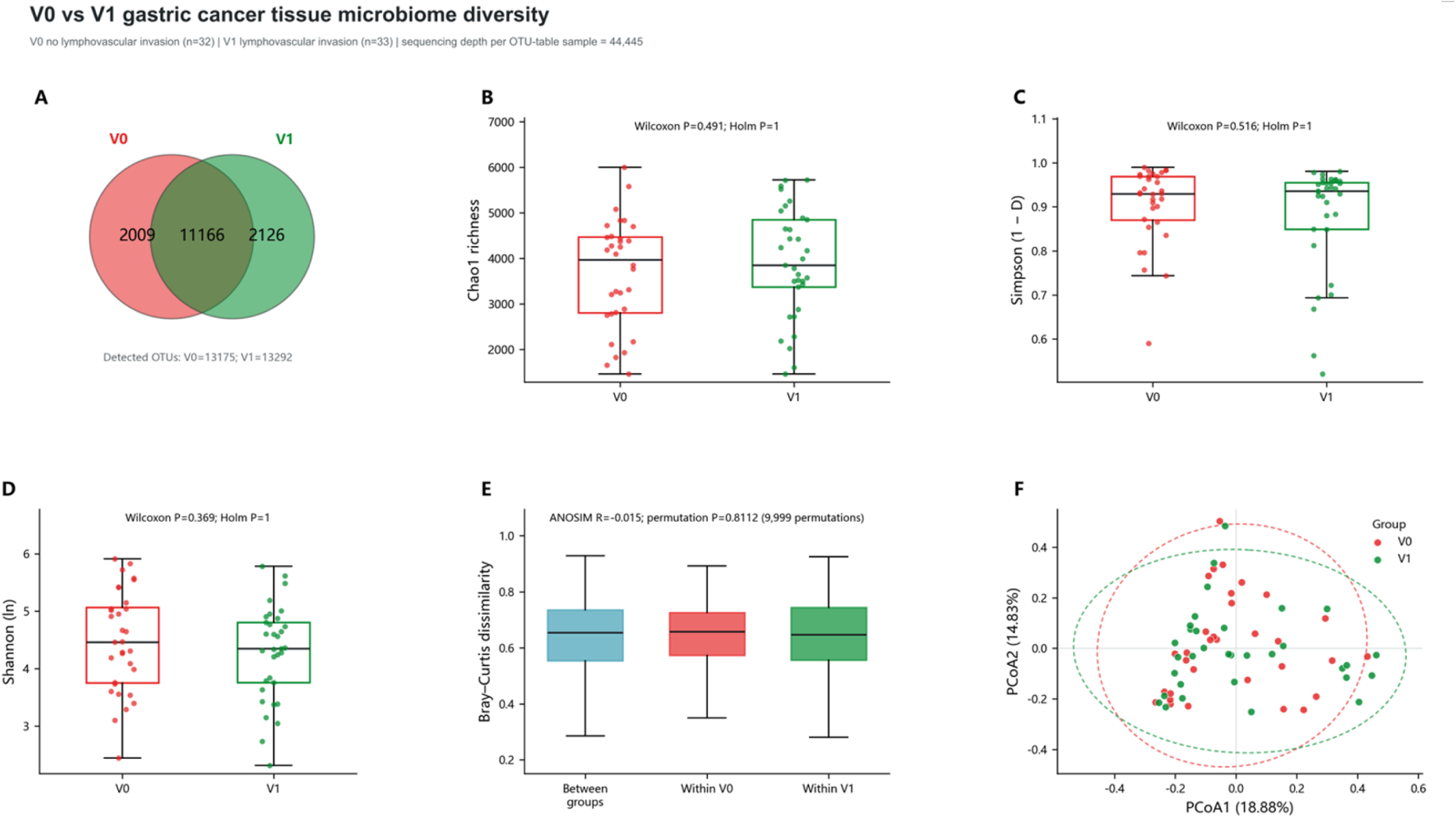
Microbiota Differ Between V1 and V0 Gastric Cancer Tissues Comparison of microbial diversity in V0 and V1 gastric cancer tissues. A, Venn diagram of OTU distribution in the V0 and V1 groups; B–D, Chao1, Simpson (1−D), and Shannon indices, respectively; E, ANOSIM based on Bray–Curtis distance; F, principal coordinates analysis (PCoA) based on Bray–Curtis distance. Differences in Chao1, Simpson, and Shannon indices between the two groups were not statistically significant (P=0.491, 0.516, and 0.369, respectively; all Holm-adjusted P values=1). ANOSIM showed no significant between-group difference (R=−0.015, 9,999 permutations, P=0.8112); PCoA1 and PCoA2 explained 18.88% and 14.83% of community variation, respectively.

**Figure 2.**
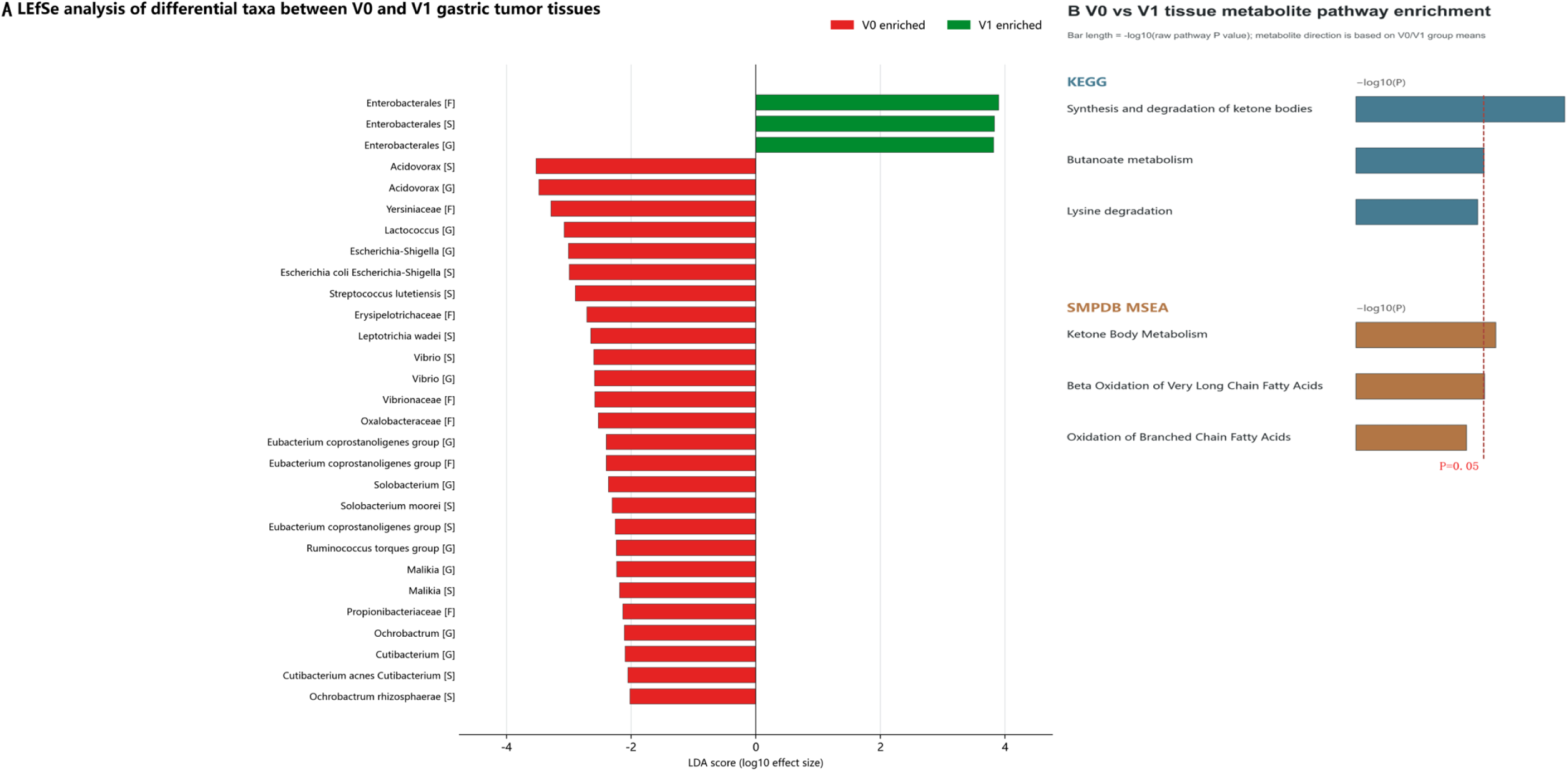
LEfSe-LDA differential abundance scores for tumor-associated taxa A, LEfSe analysis of differentially abundant taxa between V0 and V1 gastric cancer tissues. LEfSe was performed on relative abundance at the species level; inclusion criteria were P<0.05 for both the Kruskal–Wallis and Wilcoxon tests and an LDA score >2. Red indicates taxa enriched in V0, and green indicates taxa enriched in V1. The V1 group was primarily enriched for *Enterobacteriaceae, Enterobacter*, and *Enterobacter*-related taxa; the V0 group was primarily enriched for Acidovorax, Lactococcus, Escherichia-Shigella, Vibrio, Solobacterium, Malikia, Ochrobactrum, and Cutibacterium, among others. B, metabolite pathway enrichment analysis in V0 and V1 gastric cancer tissues. Metabolite pathway enrichment results based on KEGG and SMPDB are shown; bar length indicates the significance level of the raw pathway P value, and color indicates the database source. The mean 3-hydroxybutyrate (3-HB) level was higher in V1 than in V0 (220.79 vs. 78.15 nmol/g, raw P=0.0165). Ketone-body synthesis and degradation, butyrate metabolism, and ketone-body metabolism pathways showed nominal enrichment signals.

### 3.2. Metabolomics Shows Differential Metabolites and Related Metabolic Pathways in Gastric Cancer

Untargeted metabolomics was used to compare metabolites between the lymphovascular invasion V1 group and the non-invasion V0 group in gastric cancer. The model showed good stability and validity (Figure 3A–D). VIP and Z-SCORE plot analyses identified five significantly differential metabolites between the two groups, including both upregulated and downregulated metabolites (Figure 3E–F).

**Figure 3.**
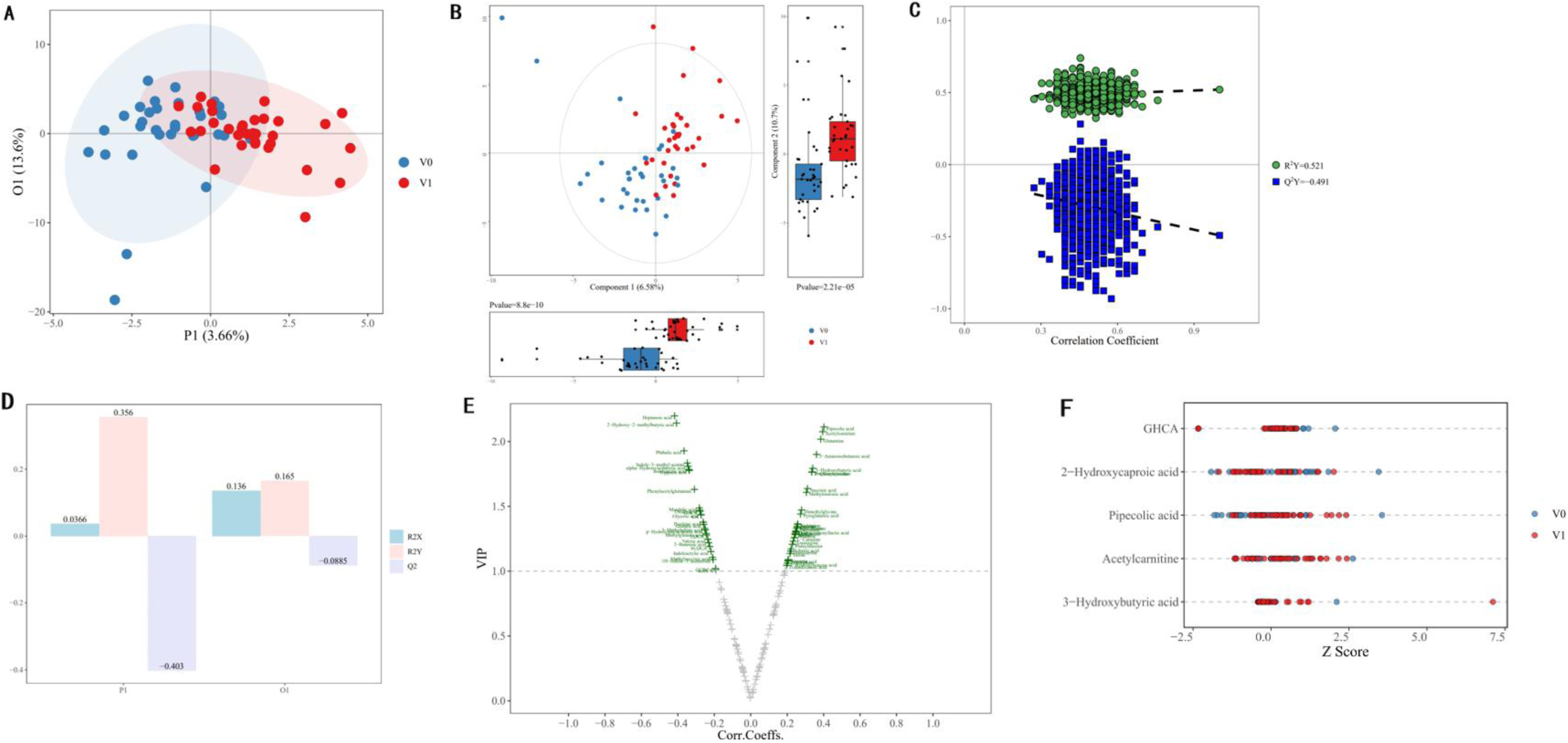
Model Stability and Metabolite Changes in the Lymphovascular Invasion V1 and Non-Invasion V0 Groups A–B: metabolite OPLS-DA score plot and PLSDA_Score_with_Boxplot_with_Points. The horizontal axis shows the first principal component and the vertical axis the second; ellipses represent 95% confidence intervals. Points of the same color represent biological replicate samples from the same group, and their distribution reflects between- and within-group differences. C–D: metabolite permutation-test histograms. The horizontal axis indicates the permutation proportion (i.e., the proportion in which the original order of the Y variable in the model is retained), and the vertical axis shows R2 and Q2 values. Green points represent R2 and blue points represent Q2; the two dashed lines are the regression lines for R2 and Q2. The R2 and Q2 values in the upper-right corner correspond to a permutation proportion of 1, i.e., the R2 and Q2 values of the original model. E: VIP plot for metabolite variable selection. The horizontal axis, Corr.Coeffs., is the correlation coefficient, ranging approximately from −1 to +1. The vertical axis is the variable importance in projection (VIP), indicating each metabolite’s contribution to group discrimination. Green metabolites above the dashed VIP=1 line are generally candidate important metabolites selected by the model; their left or right positions indicate negative or positive correlation coefficients, respectively. Gray points are metabolites with VIP≤1. F, Z-scores of the five significantly differential metabolites. The horizontal axis shows Z Score; positive values are above the reference mean and negative values below it. The vertical axis lists GHCA, 2-hydroxycaproic acid, pipecolic acid, acetylcarnitine, and 3-hydroxybutyric acid. Blue indicates V0 and red indicates V1.

Differential metabolite analysis compared 155 metabolites in the combined V0-high and V1-low groups among V0 samples. Five metabolites had P<0.05: 3-hydroxybutyrate, acetylcarnitine, and pipecolic acid were higher in V1, whereas GHCA and 2-hydroxycaproic acid were lower in V1. Among the 155 metabolites compared between the V0-high and V1-low groups in V0 samples, three had P<0.05: indolelactic acid, 2-hydroxybutyrate, and mandelic acid(**Figure 4**).

**Figure 4.**
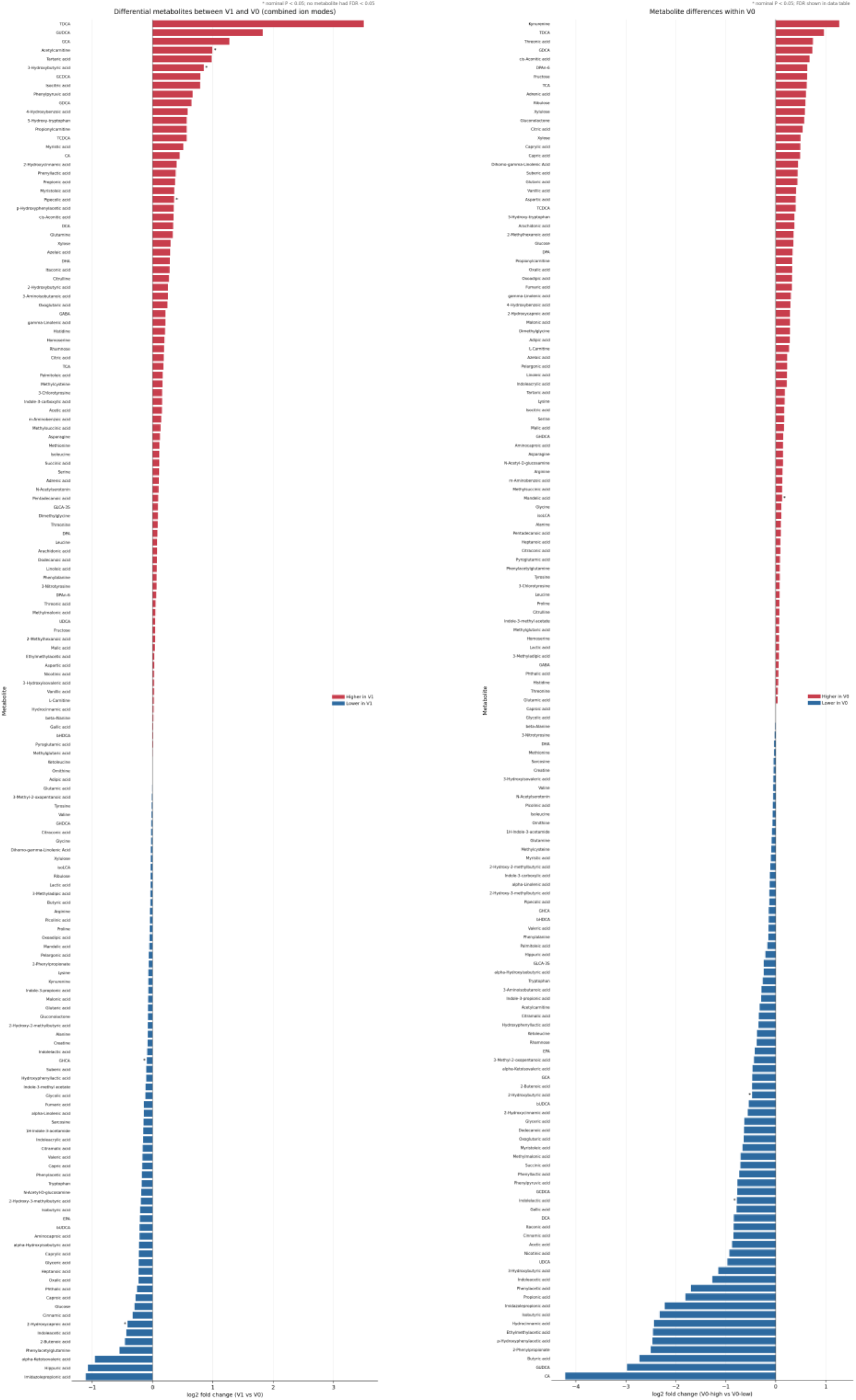
Screening of Differential Metabolites Between the Two Groups (V1 vs. V0) A, butterfly plot of differential metabolites across all metabolites in the V1 and V0 groups. The horizontal axis shows the log₂ fold change (log₂FC) in V1 relative to V0, and the vertical axis shows differential metabolites. Red indicates higher relative abundance in V1 (log₂FC >0), and blue indicates lower relative abundance in V1 (log₂FC <0). Asterisks indicate P<0.05. B, butterfly plot of differential metabolites between the M-high and M-low subgroups within the V0 group. The horizontal axis shows the log₂ fold change of metabolites in M-high relative to M-low; positive values indicate higher relative abundance in M-high, and negative values indicate higher relative abundance in M-low. Red indicates higher values in M-high, and blue indicates higher values in M-low. Differences were tested using the two-sided Mann–Whitney U test, with multiple-testing correction by the Benjamini–Hochberg method.

In KEGG analysis, the P values for the ketone-body synthesis and degradation pathway (P=0.00746) and butyrate metabolism pathway (P=0.0491) were below 0.05; the lysine degradation pathway did not meet this threshold (P=0.0575). In MetPA analysis, the ketone-body synthesis and degradation pathway had the highest impact value (0.125). In MSEA analysis, the P values for ketone-body metabolism (P=0.0376) and very-long-chain fatty acid β-oxidation (P=0.0490) were below 0.05; branched-chain fatty acid oxidation did not meet this threshold (P=0.0743)**(Figure 5)**.

**Figure 5.**
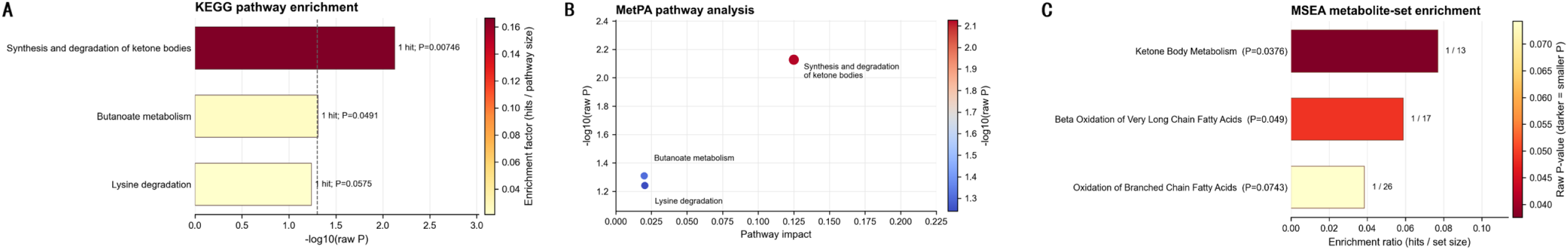
Pathway Analysis of Differential Metabolites in the V1 and V0 Groups (A) KEGG pathway enrichment plot: the horizontal axis shows −log₁₀(P value), bar color indicates the enrichment factor, and labels beside the bars indicate the number of differential metabolites hitting the pathway and the P value. (B) MetPA pathway analysis bubble plot: the horizontal axis shows pathway impact, the vertical axis shows −log₁₀(P value), bubble size indicates pathway impact, and color indicates −log₁₀(P value). (C) MSEA metabolite-set enrichment plot: the horizontal axis shows the enrichment ratio (number of hit metabolites/size of metabolite set), and color indicates the P value; darker colors represent smaller P values.

### 3.3. Interactions Between Differential Intratumoral Microbiota and Differential Metabolites

Association analysis of 16S sequencing and metabolomics data primarily used statistical algorithms to identify significant correlations between differential intratumoral microbiota and metabolites. The three screening methods shared four candidate metabolites; random forest and SVM-RFE also shared one additional feature. In the random forest ranking, 3-hydroxybutyrate had the highest importance, followed by 2-hydroxycaproic acid, GHCA, acetylcarnitine, and pipecolic acid. Boruta classified 2-hydroxycaproic acid, acetylcarnitine, 3-hydroxybutyrate, and GHCA as confirmed features; pipecolic acid was not confirmed. The three analysis methods confirmed that 3-hydroxybutyrate was mainly associated with *Enterobacter* and gastric cancer metastasis.

In the Mantel analysis, the association between α-ketoisovalerate and *Enterobacterales*-related microbiota was nominally significant (Mantel r=0.151, P=0.011); the other metabolites shown did not reach nominal P<0.05. Spearman analysis showed that 3-hydroxybutyrate was correlated with microbial abundance, but not significantly (ρ=−0.065, P=0.608); GHCA showed a positive correlation (ρ=0.261, P=0.035). In summary, five analyses repeatedly validated that *Enterobacter* negatively regulates 3-hydroxybutyrate, causing gastric cancer metastasis**(Figure 6)**.

**Figure 6.**
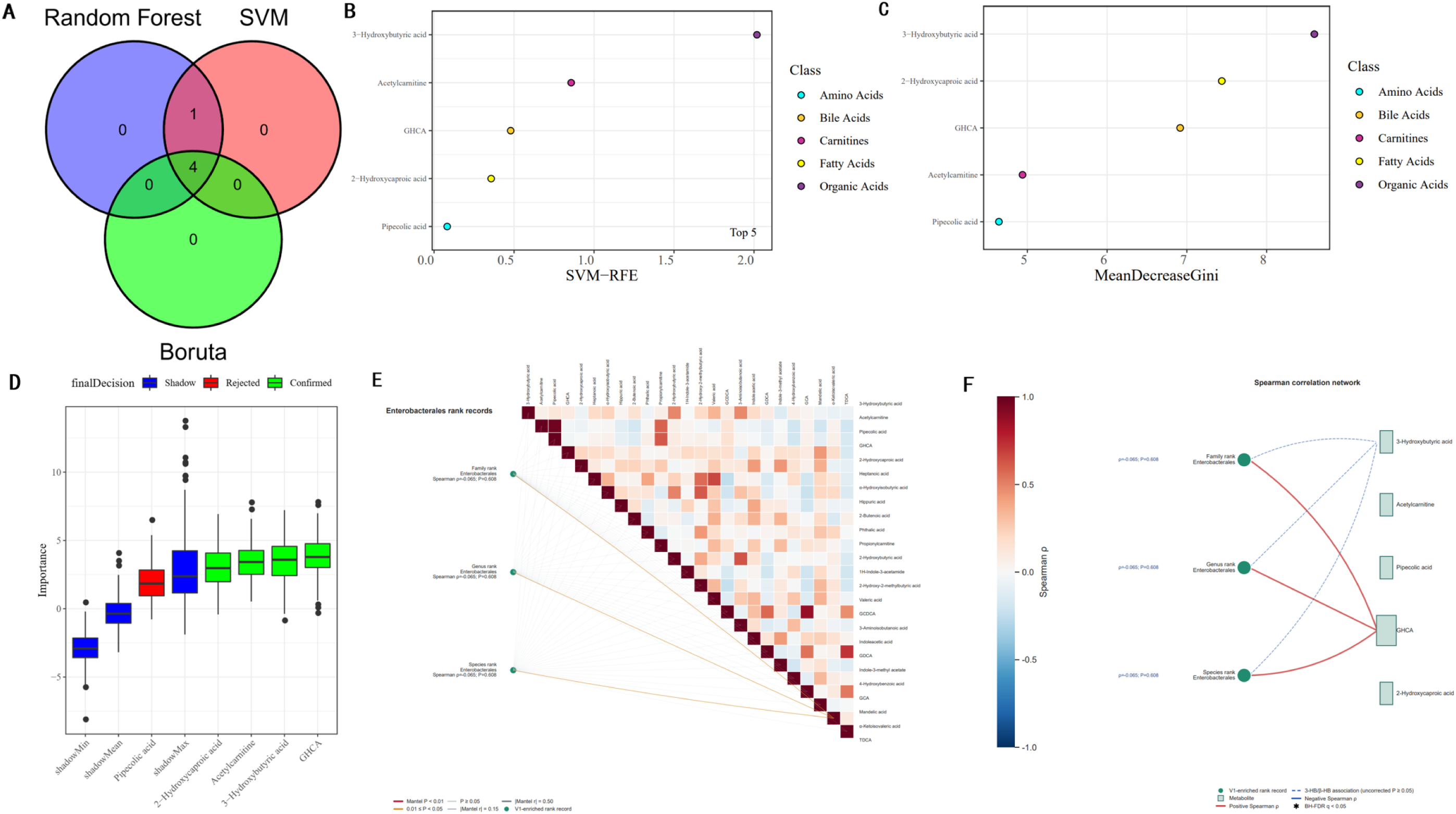
Candidate metabolites selected by multiple feature-selection methods and their association with *Enterobacterales*-related microbiota among differential intratumoral microbes in V1 and V0 groups. Candidate metabolites selected by multiple feature-selection methods and their association with *Enterobacterales*-related microbiota. A, Venn diagram of random forest, SVM-RFE, and Boruta results; numbers indicate the intersections of candidate features selected by each method. B, top five metabolites selected by random forest; the horizontal axis shows MeanDecreaseGini variable importance. C, top five metabolites selected by SVM-RFE and their ranking scores. D, Boruta feature-importance distribution; green, red, and blue indicate confirmed, rejected, and shadow features, respectively. E, Mantel test showing associations between *Enterobacterales*-related microbiota and the top 25 differential metabolites; the heat map shows Spearman correlations among metabolites, line color indicates the Mantel-test P-value interval, and line width indicates correlation strength. F, Spearman correlation network between *Enterobacterales*-related microbiota and metabolites; red lines indicate positive correlations, and blue dashed lines indicate negative correlations that did not reach statistical significance.

### 3.4. Clinical Follow-up Data Validate an Association Between Candidate Bacteria and Postoperative Prognosis

Using comparisons of a novel XGboost model, Kaplan–Meier curves, random forest, and a multivariable nomogram, we included LVI (P<0.001), pT (P=0.004), grouped positive lymph node count (P<0.001), *Enterobacterales* abundance (P=0.454), maximum tumor diameter (P=0.150), and BMI (P=0.887), and found that the candidate bacteria were indeed associated with gastric cancer prognosis. The XGboost model included 64 patients and 36 outcome events, including five patients with baseline pM1/stage IV disease. The XGBoost Cox model included *Enterobacterales* abundance, lymphovascular invasion, pT stage, positive lymph node count, maximum tumor diameter, and BMI, but not age. Event-stratified cross-validation was repeated 10 times with five folds per repetition; fold-level out-of-fold C-indices were reported, and TreeSHAP values were calculated for out-of-fold predictions. The model used fixed parameters: max_depth=1, eta=0.03, min_child_weight=5, lambda=5, alpha=0.25, subsample=0.8, and colsample_bytree=0.8, with 250 training rounds; pT was one-hot encoded. SHAP values represent each factor’s contribution to the model’s Cox log-risk, not absolute recurrence probability. Categorical-variable encodings and their SHAP contributions were aggregated by original factor outside the validation folds. The analysis set comprised 64 cases and 36 recurrence/progression events, including five baseline pM1/stage IV patients. The fixed six-factor XGBoost Cox model used 10 repetitions of five-fold cross-validation; before the test folds from each repetition were combined for evaluation, the existing script calculated the C-index separately for each fold, yielding 50 fold scores. The model including *Enterobacterales* had a mean fold score of 0.748, standard deviation of 0.108, median of 0.754, and range of 0.491–0.944; the 2.5th–97.5th percentiles of fold scores were 0.526–0.914.

Under the same splits, the mean paired difference in fold-level C-index between the two models (microbe model minus clinical model) was −0.0107, with a median of 0; the 2.5th–97.5th percentiles were −0.0827 to 0.0348. Of the 50 folds, the model including bacteria scored higher in 20, the scores were equal in 15, and it scored lower in 15. Calibration: the existing XGBoost results used Cox log-risk margins and C-index; baseline cumulative risk was not estimated in each training fold, and out-of-fold survival probabilities at specified time points were not generated. The existing Kaplan–Meier plot used a six-factor penalized Cox model: after fitting to the full sample, groups were split at the median of the full-sample linear predictor. Raw *Enterobacterales* relative abundance was processed by adding half the smallest nonzero value among all 64 cases as a pseudocount, calculating log₂(relative abundance percentage + pseudocount), and then Z-standardizing using the mean and sample standard deviation of all 64 cases; pT one-hot encoding was also performed once on the full dataset before cross-validation. Thus, information about the test-fold distributions contributed to transformation parameters or category-column construction. “In the existing 10-repetition, five-fold analysis, the 50 fold-level C-indices had a mean of 0.748 for the XGBoost Cox model including *Enterobacterales* (between-fold SD 0.108; median 0.754; range 0.491–0.944) and 0.758 for the clinical-factor comparator (SD 0.101; median 0.770; range 0.491–0.926). The mean paired fold-level difference was −0.011 (microbe model minus comparator; descriptive 2.5th–97.5th percentiles, −0.083 to 0.035).

In the XGBoost survival model, random survival forest permutation-importance ranking, and Kaplan–Meier analyses, repeated validation showed marked stratified associations of lymphovascular invasion, pT stage and lymph node burden, and *Enterobacterales* abundance with recurrence/progression outcomes**(Figure 7)**.

**Figure 7.**
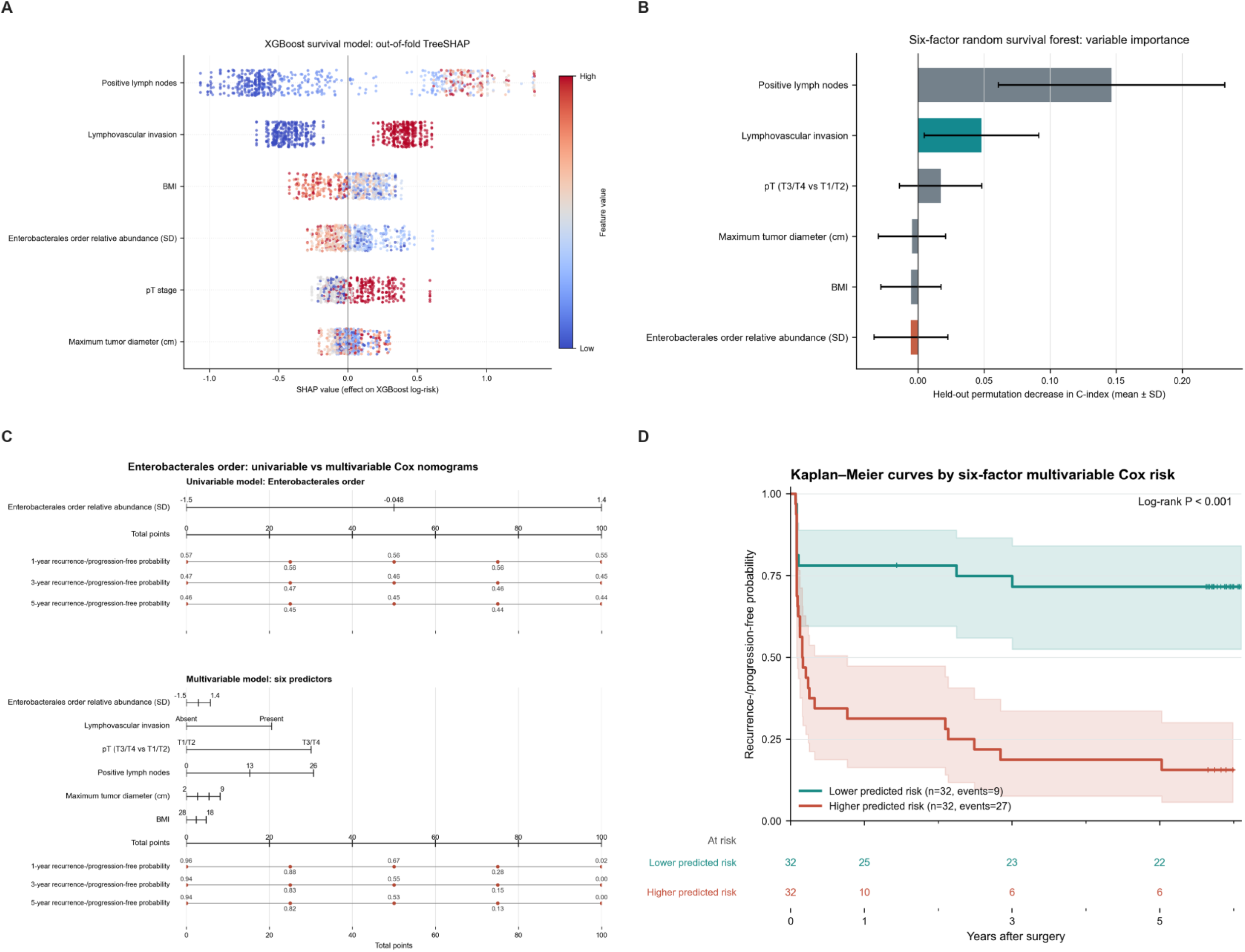
Combined plot of model interpretation, variable importance, Cox nomogram, and Kaplan–Meier analysis for six candidate factors in recurrence/progression risk prediction. Model interpretation, variable importance, Cox nomogram, and Kaplan–Meier analysis for six candidate factors in recurrence/progression risk prediction. A, SHAP summary plot for the XGBoost survival model; each point represents one sample, the horizontal axis indicates the factor’s contribution to predicted model risk, and color indicates the relative value of that factor in the sample. B, permutation variable importance in the six-factor random survival forest, expressed as the decrease in C-index after permuting a variable; error bars indicate variation across repeated permutations. C, univariable and multivariable Cox regression nomograms for estimating 1-, 3-, and 5-year recurrence/progression-free probability based on each factor individually or all six factors together. D, Kaplan–Meier recurrence/progression-free curves stratified by the multivariable model; shading indicates confidence intervals, and groups were compared using the log-rank test. Candidate factors included *Enterobacterales* relative abundance, lymphovascular invasion, pT stage, number of positive lymph nodes, maximum tumor diameter, and BMI.

### 3.5. Network Pharmacology Screening

We performed STRING database network pharmacology screening for the metabolite 3-HB to identify drugs that might inhibit gastric cancer metastasis and progression. We found that OXCT1 had the highest degree (14). D574-0246 and pimozide were both located in the core layer. According to the literature and pharmacological interpretation, 3-HB is converted by BDH1 to acetoacetate, which then participates in ketone-body utilization through OXCT1. Inhibition of OXCT1 is expected to affect downstream ketone-body degradation (ketolysis), indirectly blocking 3-HB production**(Figure 8)**.

**Figure 8.**
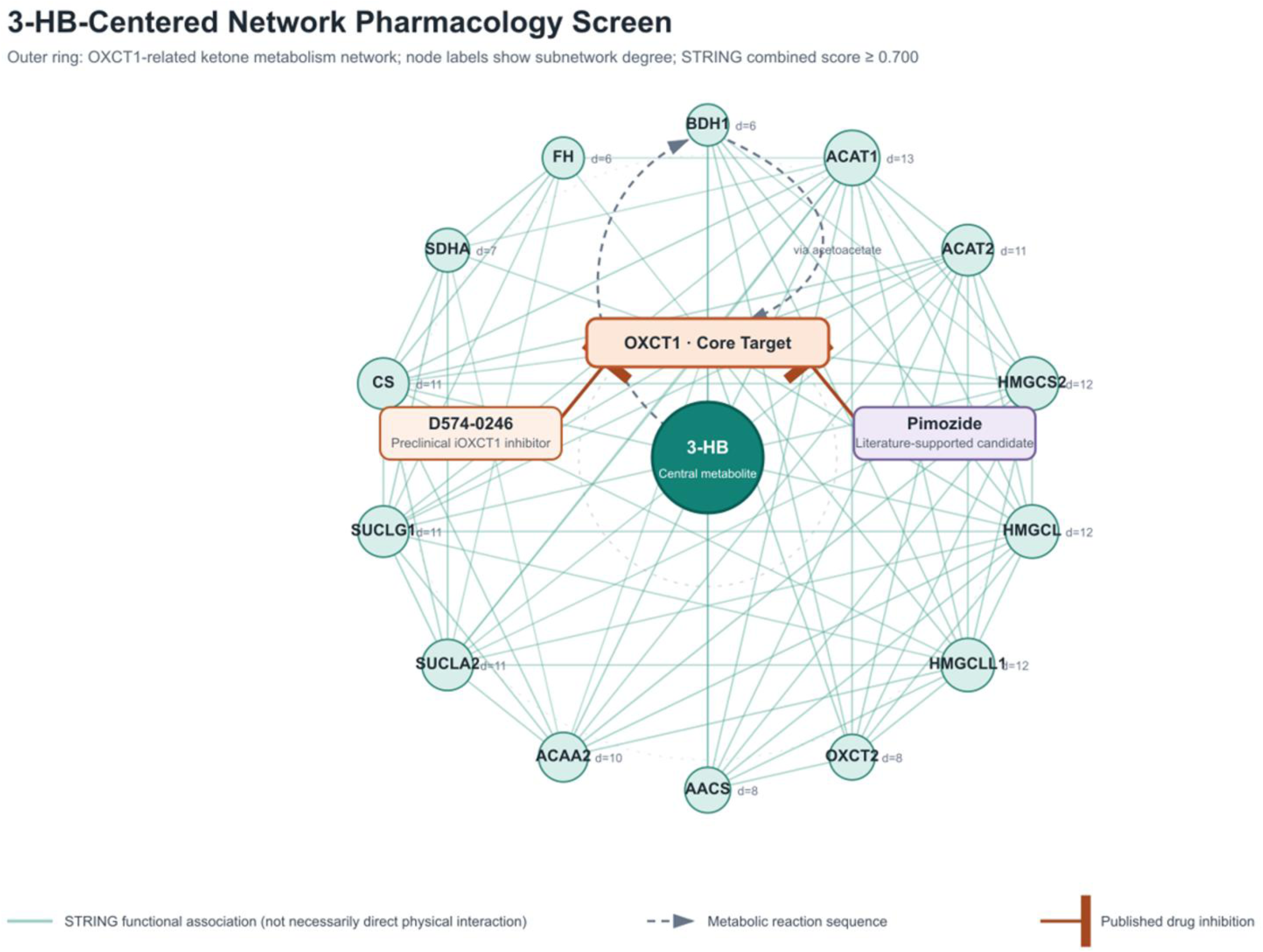
Network pharmacology screening of candidate OXCT1 inhibitors centered on 3-HB. Node size and the labeled “degree” value represent the connectivity of that node within this subnetwork. STRING functional associations are shown as light cyan lines (combined score ≥0.700); dashed arrows indicate metabolic order; lines with a blunt end indicate drug inhibition reported in the literature. STRING associations do not necessarily represent direct physical interactions. “Degree” applies only to this subnetwork.

To further validate the feasibility of the two drug targets, we performed 50 ns molecular dynamics validation**(Figure 9)**.

**Figure 9.**
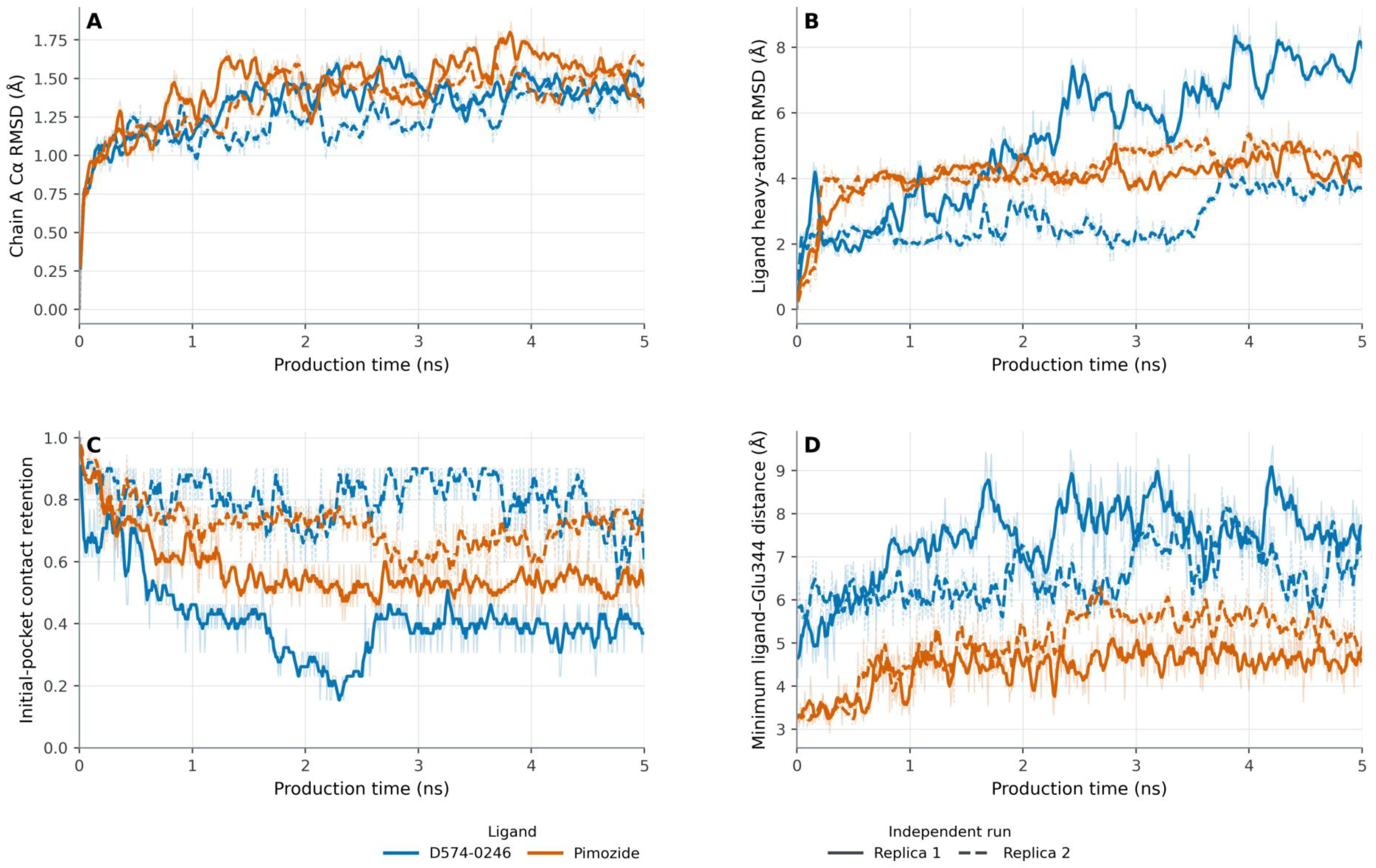
Stability analysis of OXCT1–D574-0246 and OXCT1–Pimozide complexes in two independent 5 ns explicit-solvent molecular dynamics pilot simulations. (A) Root mean square deviation (RMSD) of OXCT1 chain A Cα atoms after fitting to the first production-phase conformation. (B) Ligand heavy-atom RMSD after local backbone alignment of the binding pocket and correction for periodic boundary effects. (C) Proportion of residues among the initially docked binding-pocket contacts that remained within 4.5 Å of the ligand. (D) Minimum distance between ligand heavy atoms and chain A Glu344. Pale thin lines indicate values sampled every 10 ps; thicker curves indicate the centered 50 ps moving average. Colors indicate different ligands, and line types indicate independent replicates. Ligand coordinates in the periodic-boundary analysis were reconstructed according to the ligand SDF bond graph. Both independent replicates for each ligand are shown.

Results: The two D574-0246 replicates had ligand RMSDs of 7.42 Å and 3.72 Å, respectively, at the end of the simulation, and initial pocket-contact retention rates of 0.38 and 0.75, respectively, indicating reproducible stable binding. The two Pimozide replicates had end-of-simulation ligand RMSDs of 4.51 Å and 4.79 Å, respectively, and pocket-contact retention rates of 0.53 and 0.71, suggesting some degree of binding-pose retention in both short simulations.

## 4. Discussion

We explored the relationships among microbes, metabolites, and clinical outcomes. We integrated 16S rRNA sequencing of gastric cancer tissue, metabolomics, and follow-up data to compare cases with positive (V1) and negative (V0) lymphovascular invasion. LEfSe screening identified differences in 3-hydroxybutyrate and some metabolic pathways.

The Chao1, Simpson, and Shannon indices showed some degree of statistical significance in the differences between V0 and V1 tissues. ANOSIM also supported separation of the overall community structure. LEfSe listed *Enterobacteriaceae, Enterobacter*, and *Enterobacter*-related annotations as candidate taxa enriched on the V1 side, while several other taxa were on the V0 side. LEfSe screening results should be interpreted as candidate differences that depend on the current data and thresholds.

This interpretation is particularly important for gastric cancer tissue. Tumor tissue is generally a low-microbial-biomass sample, and reagents, the laboratory environment, and batch differences may all affect low-abundance taxonomic results. Without verifiable extraction blanks, PCR negative controls, and absolute-load data, contamination or compositional effects cannot be adequately excluded. In addition, all samples in this study were tumor tissues, without paired adjacent mucosa; therefore, we cannot determine whether candidate taxa are specific to tumor tissue or the direction of their change relative to normal gastric mucosa. Existing gastric cancer microbiome studies support an association between gastric ecology and disease, but taxonomic findings vary across studies with population, sampling, and detection workflow. The candidate taxa in this study therefore require replication in independent cohorts with adequate clinical annotation.[81–88]

This study reports higher 3-hydroxybutyrate (3-HB, also called β-HB) signal in V1 tissue than in V0, and observed between-group differences in several metabolites. However, among 155 metabolite comparisons, P<0.05. These differences are therefore suitable for proposing directions for subsequent targeted validation. Ketone-body synthesis and degradation, butyrate metabolism, and ketone-body metabolism pathways also showed nominal enrichment, but these findings were driven primarily by the same 3-HB annotation; they are not independent evidence and a single metabolite cannot establish pathway activity, metabolic direction, or altered flux.

The biological source of the tissue β-HB signal remains unclear. Fasting duration, nutritional status, perioperative stress, systemic catabolism, hepatic ketone-body production, and uptake by tumor and stromal cells may all affect the measured value. Previous models have reported inconsistent relationships between β-HB and tumor progression, suggesting that its effects may depend on tumor type, concentration, cellular state, and metabolic context.[45–48, 50–52, 54, 56–61, 63, 64] This study did not record fasting or perioperative status and did not measure paired plasma β-HB; therefore, it cannot distinguish a circulating source from local metabolism or conclude that the tissue β-HB difference was produced or regulated by microbes. Future work should use isotope-labeled internal standards for quantification, collect paired tumor, adjacent tissue, and plasma, and record fasting before sampling and perioperative information. If the aim is to determine source or flux, isotope tracing should be added rather than relying only on static abundance.

In the Spearman analysis combining V0 and V1 samples, GHCA was positively correlated with an *Enterobacterales* taxonomic record (ρ=0.261, nominal P=0.035), but the FDR was 0.177; thus, the association was not significant after multiple-testing correction. The Mantel analysis likewise screened nominal signals among multiple combinations of taxonomic records and metabolites. The combined analysis of the two groups may also be affected by shared changes according to LVI group: if a taxonomic record and a metabolite are each associated with group, a correlation may arise in the combined sample even when there is no direct biological relationship between them. Subsequent analyses should adjust for or stratify by group and prespecify a limited set of candidate pairs in independent samples. The current data support only a correlation hypothesis; they cannot prove that bacteria produce, consume, or regulate a metabolite, nor establish the temporal order of changes.[66, 68, 69, 72–79]

Follow-up analyses showed poorer recurrence/progression-free outcomes in groups positive for LVI, with higher pT stage, and with greater lymph node burden; maximum tumor diameter and BMI, grouped using the cutoffs shown in the figure, did not show significant differences. These findings are consistent with the clinical understanding that LVI and tumor burden reflect features of invasive disease. However, Kaplan–Meier/log-rank analyses are unadjusted comparisons after grouping and are not equivalent to independent effects in multivariable Cox regression.[9–18] If the manuscript is to claim that a factor is an independent prognostic factor, it should report adjusted HRs, 95% confidence intervals, P values, and model diagnostics.

The relative contributions in XGBoost SHAP or variable importance in the random survival forest should not be interpreted as independent prognostic effects. SHAP describes the prediction decomposition of a particular model; variable importance reflects the model’s dependence on input variables, and both are affected by the sample, correlations among variables, and model specification. The current local follow-up analysis included 64 patients, 36 events, and six features, and also included baseline pM1/stage IV cases. Ten repetitions of five-fold cross-validation can assess internal generalization but cannot replace nested feature selection/tuning, independent external validation, calibration assessment, or confidence intervals.[98–100]

A strength of this study is that it mapped microbiome and metabolomics samples to clinical LVI groups and discussed histological endpoints, molecular surrogate indicators, and follow-up outcomes separately. It also reported negative or non-significant-after-adjustment findings, reducing the risk of describing only positive results. Limitations include the small, single-center, cross-sectional tumor-tissue design; lack of adjacent normal tissue; insufficient negative-control and absolute microbial-load information for low-biomass microbiome analysis; no significant metabolite or pathway results after multiple comparisons; lack of paired plasma β-HB measurement and fasting/perioperative information; inconsistencies in taxonomic level and metabolomics-platform descriptions in different parts of the manuscript; limited event counts in follow-up models; and the fact that some figure-based stratified analyses cannot replace adjusted models. Collectively, these limitations mean that the current evidence is insufficient to support a mechanistic conclusion that microbes promote LVI or metastasis through β-HB.

Future studies should proceed in a validation sequence. First, in an independent gastric cancer cohort, preregister the primary taxonomic endpoint and analysis thresholds, and use extraction blanks, PCR negative/positive controls, batch randomization, absolute microbial-load measurement, and orthogonal species- or strain-level identification to determine whether the *Enterobacter*-related signal can be replicated. Second, include paired tumor, adjacent tissue, and plasma; quantify β-HB using isotope-labeled internal standards; record fasting, nutritional, and perioperative variables; and test whether microbial abundance and β-HB remain associated after controlling for group and clinical confounders. Only after these clinical and technical validations have passed would mechanistic experiments be appropriate: manipulate candidate bacteria or host ketone-handling nodes in validated gastric cancer models and endothelial/lymphatic endothelial co-culture systems, measure metabolite flux, transendothelial migration, barrier function, and LVI-related phenotypes, and determine the causal chain through blocking and rescue experiments.[73–88]

This study suggests taxonomic and metabolic candidate signals in gastric cancer LVI groups that warrant validation and shows that clinicopathological burden is associated with follow-up outcomes; however, the β-HB and pathway signals, cross-omics correlations, and prognostic effects of candidate bacteria provide evidence sufficient to support causal conclusions or clinical application.

## 5. Conclusion

In 65 paired gastric cancer tissues, this study observed several candidate taxonomic differences between V1 and V0, but alpha diversity and ANOSIM showed between-group differences. LEfSe suggested enrichment of *Enterobacter*-related taxonomic records on the V1 side; because the taxonomic annotations include *Enterobacteriaceae, Enterobacter*, and *Enterobacter* species, this signal should be regarded as a relative-abundance candidate. β-HB and several metabolites and metabolic pathways showed differences. Follow-up models support associations of LVI, pT, and lymph node burden with outcome stratification; *Enterobacterales* abundance itself showed a significant individual association. Future studies should include extraction blanks and PCR negative controls, absolute microbial-load measurements, adjacent non-tumor tissue, paired plasma, isotope-labeled internal-standard quantification of β-HB, and recording of fasting and perioperative status in independent cohorts; mechanistic claims also require validation through strain confirmation, perturbation, and rescue experiments.

## 6. Declarations

## Consent for Publication

Everyparticipant agree to publish the paper

## Author Contributions

Conceptualization: D.W., P.R., J.Y.G.; Writing - review and editing: G.L., R.P., Q.W., J.Y.G., Z.W., and Y.S.; Project administration: Q.W., M.R. and T.T.L. All authors have read and agreed to the published version of the manuscript.

## Informed consent

Informed consent was obtained from all patients.

## Ethics approval

All procedures in this study were in accordance with ethical standards of the institutional and national research committee and with the Helsinki Declaration of 1964 and later versions. This study was approved by the Ethics Committee of the Affiliated Cancer Hospital of Nanjing Medical University.

## Data availability

Human sequencing and metabolomics raw data should could be shared within the scope allowed by the original ethical approvals and institutional data governance(https://dataview.ncbi.nlm.nih.gov/object/PRJNA1538231?reviewer=59kjbgi9996fsr0rmi90i9abpl). Public datasets can be accessed through GSE62254, GSE246963, GSE237876, GSE163558, GSE239676, GSE261635, and TCGA-STAD.

## Abbreviation

BMI: Body mass index
LVI: Lymphovascular invasion
V0 / V1: Study-specific group labels
pTNM: Pathological tumor-node-metastasis classification
pT / pN / pM: Pathological T / N / M categories
IV: Stage IV
GEO / GSE: Gene Expression Omnibus / GEO Series
TCGA: The Cancer Genome Atlas
STAD: Stomach adenocarcinoma
HL-60: Human promyelocytic leukemia cell line 60
16S rRNA: 16S ribosomal ribonucleic acid
V4: Variable region 4
515F / 806R: Forward / reverse primer identifiers
DNA: Deoxyribonucleic acid
RNA: Ribonucleic acid
CTAB / SDS: Cetyltrimethylammonium bromide / sodium dodecyl sulfate
PCR: Polymerase chain reaction
OTU: Operational taxonomic unit
QIIME: Quantitative Insights Into Microbial Ecology
SILVA: SILVA ribosomal RNA gene database
UCHIME: UCHIME chimera detection algorithm
FLASH: Fast Length Adjustment of SHort reads
QC: Quality control
SYBR Green: Cyanine-based nucleic acid stain
BEH: Ethylene bridged hybrid
C18: Octadecylsilane, C18 bonded phase
LC-MS: Liquid chromatography–mass spectrometry
UPLC: Ultra-performance liquid chromatography
UPLC-MS/MS: Ultra-performance liquid chromatography–tandem mass spectrometry
ESI+ / ESI−: Positive / negative electrospray ionization
DepMap: Cancer Dependency Map
LINCS: Library of Integrated Network-Based Cellular Signatures
CRISPR: Clustered Regularly Interspaced Short Palindromic Repeats
NCBI: National Center for Biotechnology Information
β-HB / 3-HB: β-hydroxybutyrate / 3-hydroxybutyrate
EMT: Epithelial–mesenchymal transition
ECM: Extracellular matrix
KEGG: Kyoto Encyclopedia of Genes and Genomes
EPIC: Infinium MethylationEPIC BeadChip
CpG: Cytosine-phosphate-guanine
CNV: Copy-number variation
OXCT1: 3-oxoacid CoA-transferase 1
SLC16A1: Solute carrier family 16 member 1
VEGF-C: Vascular endothelial growth factor C
AUC: Area under the receiver operating characteristic curve
ROC: Receiver operating characteristic
CI: Confidence interval
OR: Odds ratio
HR: Hazard ratio
FDR: False discovery rate
BH: Benjamini–Hochberg procedure
FC: Fold change
PERMANOVA: Permutational multivariate analysis of variance
HC3: Heteroscedasticity-consistent covariance estimator 3
CAWG: Chemical Analysis Working Group
MSI: Metabolomics Standards Initiative
MIQE: Minimum Information for Publication of Quantitative Real-Time PCR Experiments
SD: Standard deviation
C-index: Concordance index
K-M: Kaplan–Meier estimator
SHAP: SHapley Additive exPlanations
Spearman ρ: Spearman rank correlation coefficient
R²: Coefficient of determination
P value: Probability value under the null hypothesis
q value: Multiple-testing adjusted significance measure

